# Mutations in chaperone genes *dnaJ* and *groEL* increase biofilm formation at the air-liquid interface in *Pseudomonas aeruginosa*

**DOI:** 10.64898/2026.12.01.770457

**Authors:** Aparna Biswas, Jennifer T. Pentz, David Smeele, Peter A. Lind

## Abstract

Biofilm formation is a major contributor to antibiotic tolerance and chronic infections in *Pseudomonas aeruginosa*. Previous studies have linked increased biofilm formation to c-di-GMP signalling, exopolysaccharide production, and quorum-sensing pathways. However, the full diversity of genetic and molecular mechanisms involved adaptation to biofilm-promoting environments remains to be elucidated. This study uses experimental evolution of 60 independent *P. aeruginosa* PAO1 populations under static conditions for five days to uncover alternative evolutionary pathways that promote adaptation at the air-liquid interface. We identified recurrent mutations in the molecular chaperone genes *dnaJ* (30 mutants) and *groEL* (3 mutants), and reconstruction of mutations in the ancestor confirmed that they increase biofilm formation and change the colony morphology. Competition assays demonstrated that most reconstructed mutants had significantly higher fitness than the wild type under static conditions. The *dnaJ* mutations reduced both swimming and swarming motility, while for the *groEL* mutants only swarming motility was impaired, suggesting distinct effects on cell physiology. These findings identify *dnaJ* and *groEL* as previously unrecognized genetic targets for increased biofilm formation and point to a possible connection with general protein misfolding and biofilm regulation.

## Introduction

*Pseudomonas aeruginosa* is an opportunistic pathogen that causes chronic and difficult-to-treat infections in immunocompromised individuals and patients with cystic fibrosis, burn wounds, and implanted medical devices (1,2). A major challenge in treating *P. aeruginosa* infections is its ability to form biofilm where bacterial cells become embedded in a self-produced matrix composed of polysaccharides, proteins, and extracellular DNA (1,3). Biofilms confer protection against environmental stresses, antibiotics and host immune responses, contributing to chronic infections and increased antimicrobial tolerance (4).

Experimental evolution under static conditions has emerged as a powerful approach for identifying adaptive mutants with increased biofilm formation at the air-liquid interface (5–11). Due to strong selection for oxygen access at the air-liquid interface, mutants with increased surface colonization and biofilm formation under static growth condition rapidly evolve and rise to high frequency in the population. These mutants often exhibit divergent colony morphologies on agar plates due to increased adhesion or increased production of extracellular polymeric substances allowing simple isolation from a population. This model system was first established in *Pseudomonas fluorescens SBW25* (5) but has since been extended to multiple *Pseudomonas* species (8,10,11). In all these species the wrinkly spreader (WS) morphotype repeatedly evolves through a diversity of mutations activating different diguanylate cyclases, resulting in increased c-di-GMP production and increased biofilm formation (6,8–11). Such mutants are also frequently found in *P. aeruginosa* clinical isolates and biofilm laboratory experiments, and are also referred to as rugose small colony variants (12–14). In addition to WS mutants, several alternative types of adaptive mutants with increased ability to colonise the air-liquid interface have been described in different *Pseudomonas* species including mutants with modified lipopolysaccharide (15), cell-chaining (7,16), or increased production of alternative polysaccharides (8,17). Whether *P. aeruginosa* evolves alternative adaptive mutants with a similar phenotypic and genetic basis under static conditions is unclear.

In this study our aim was to identify new types of adaptive biofilm mutants in *Pseudomonas aeruginosa* PAO1 using a similar static experimental evolution approach. We discovered recurrent mutations in the chaperone genes *dnaJ* and *groEL*, which led to altered colony morphology, reduced motility, and increased biofilm formation. Adaptive mutations in molecular chaperones have not previously been recognized as a major contributor to increased biofilm formation or adaptation under static conditions. This discovery provides new insights into the genetic and regulatory networks underlying biofilm development and suggests that molecular chaperones and increased protein misfolding play a role in this process.

## Results

### Experimental evolution identifies mutants with altered colony morphology

Short-term experimental evolution under static conditions was used to identify adaptive mutants with divergent colony morphologies and increased biofilm formation. Experimental evolution was performed in static growth microcosms for 5 days at 37°C with 60 independent replicate populations of *Pseudomonas aeruginosa*. From these evolved populations, 33 adaptive independent mutants with divergent colony morphology, that differed from the ancestral wild-type phenotype and the commonly observed wrinkly spreader or *lasR*^-^ morphotypes, were isolated.

### Multiple mutations in chaperone genes, *dnaJ* and *groEL* are associated with enhanced biofilm phenotypes

Whole-genome sequencing of four mutants revealed four nonsynonymous mutations in the molecular chaperone genes *dnaJ* (Q186* and G203 fs) and *groEL* (P450L and dup Q436) (Fig. 1). Sanger sequencing of *dnaJ* and *groEL* was then used to identify 28 additional mutants with mutations in *dnaJ* and one more with a mutation in *groEL* (Fig. 1, full details in Table S1). Notably, the majority of mutations identified in *dnaJ* were predicted loss-of-function alleles, including frameshift mutations and premature stop codons, but none were detected within the highly conserved N-terminal J domain (Fig. 1). The highly conserved N-terminal J-domain of DnaJ mediates interaction with the Hsp70 chaperone DnaK and is responsible for stimulating DnaK ATPase activity, a crucial step in the chaperone-mediated protein-folding cycle (18,19). The absence of mutations in this region suggest selection to maintain partial DnaJ-DnaK function, as loss of the J domain would likely lead to complete loss of chaperone activity and major defects in protein folding. Surprisingly, given that many possible loss-of-function mutations are expected to be possible in this region, more than half of the *dnaJ* mutations (17 out of 30) resulted in truncations at six different glutamine codons all resulting in a change from CAG to TAG.

**Fig. 1.**
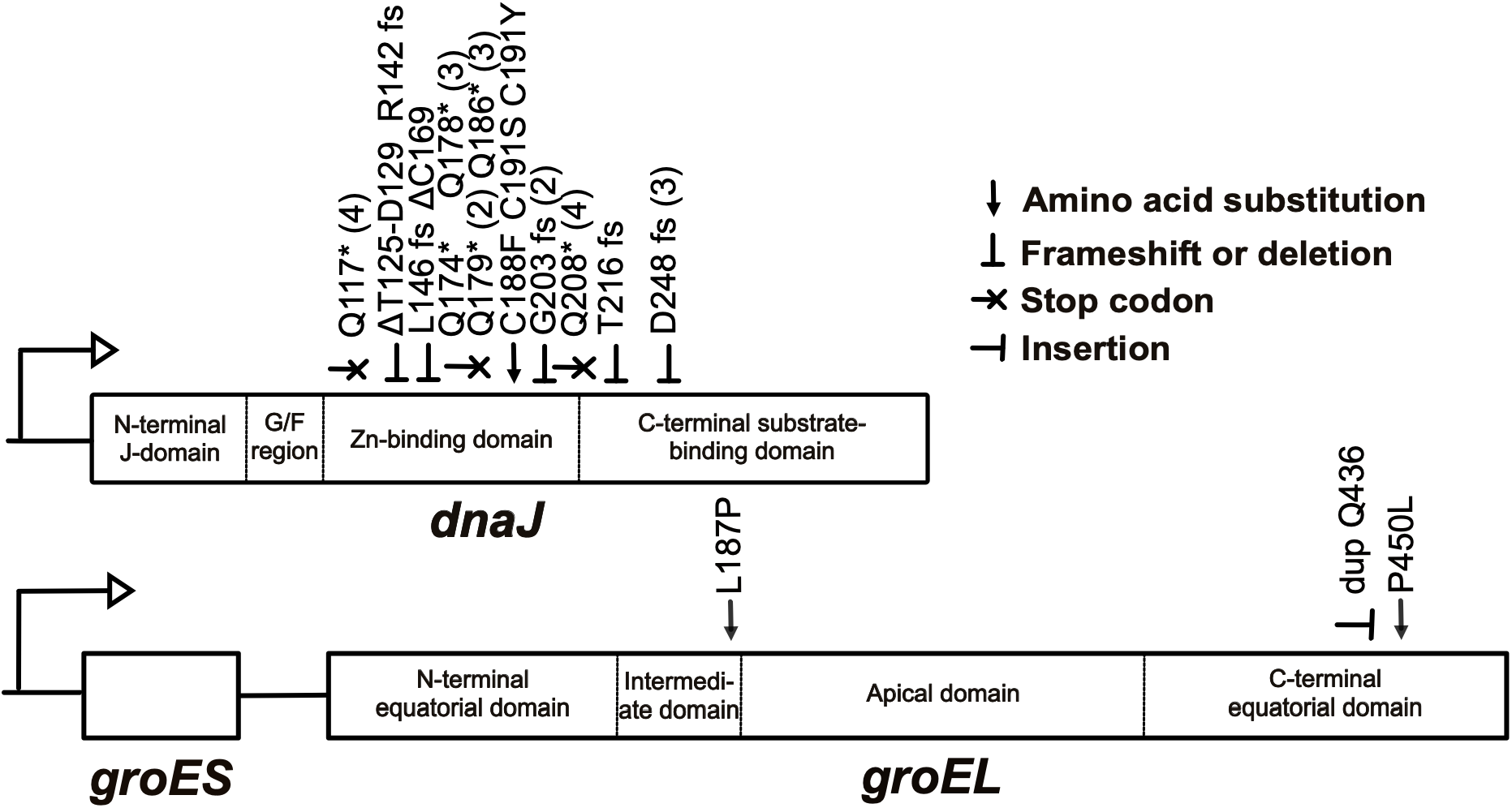
Mutations in the molecular chaperone genes *dnaJ* and *groEL*. Schematic representation of the *dnaJ* and *groES-groEL* operons showing the positions of mutations observed in evolved strains of *P. aeruginosa* PAO1.

The identified *groEL* mutations are not located within the canonical GroES-binding interface of the apical domain, but in the intermediate and C-terminal equatorial domains that regulate ATP-dependent conformational changes and inter-domain communication. The mutations are therefore expected to impact GroEL-GroES activity indirectly by changing allosteric signalling or substrate folding efficiency instead of disrupting cochaperone binding.

### Reconstructed *dnaJ* and *groEL* mutants promote biofilm formation while reducing motility

Three mutations in *dnaJ* (Q186**\*,** Q208**\*,** and D248fs) and two mutations in *groEL* (P450L and dup Q436) were reconstructed in the ancestral PAO1 genetic background to determine whether the mutations identified in experimentally evolved isolates caused the observed phenotypes. In addition, a complete *dnaJ* deletion mutant (Δ*dnaJ*) was made to further confirm the role of this molecular chaperone and investigate the role of the J domain. A mini-Tn7 with a *lacZ* gene was also introduced into the ancestor to allow for blue-white screening in competition fitness assays. Phenotypic characterization revealed that both evolved and reconstructed mutants exhibited different colony morphologies compared with the ancestral strain (Fig. 2). Biofilm assays under static conditions showed that mutants carrying *dnaJ* or *groEL* mutations produced more biofilm at the air-liquid interface and frequently developed robust biofilm pellicles (Fig. 2), demonstrating a causal relationship between chaperone gene mutations and enhanced biofilm formation.

**Fig. 2.**
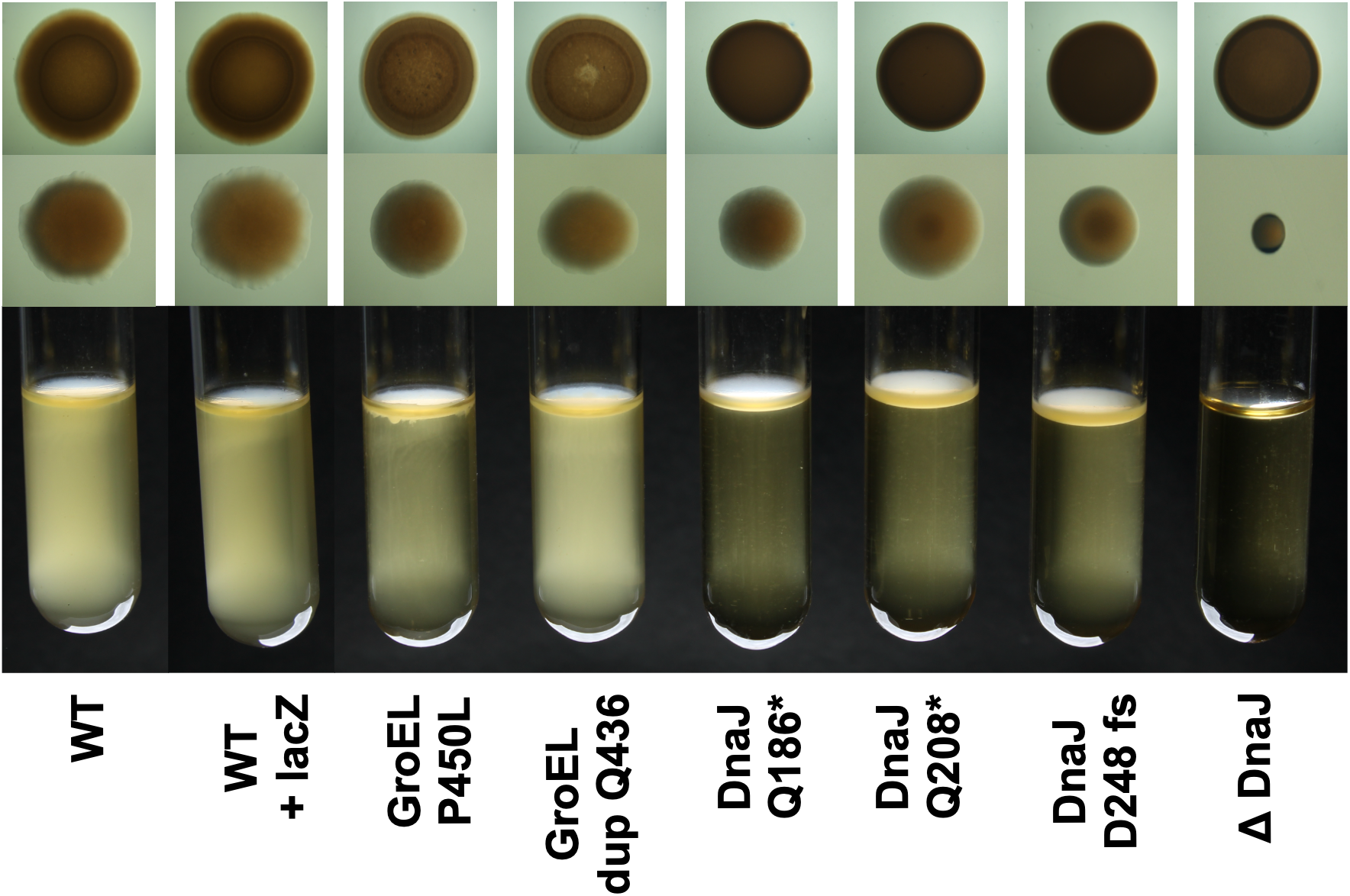
Phenotypic characterization of wild-type and chaperone mutants of *Pseudomonas aeruginosa*. Top: Colony morphology after 16 h of growth started with a 10 μl drop of overnight culture. Middle: Colony morphology after 18 h incubation grown from a single cell. Bottom: Biofilm formation at the air-liquid interface after 16 h of static incubation.

All mutants also exhibited defects in flagellum-mediated motility when compared to the ancestor. There was a reduction in swimming and swarming motility for *dnaJ* mutants (Dunnett’s T3 test, swimming *P*<10^-5^, swarming *P*<10^-8^) while only swarming motility was significantly reduced for the two *groEL* mutants) (*P*<10^-7^) (Fig. 3A, Table S2, Fig. 3B, Table S3). Twitching motility was similar for the *groEL* mutants with minor reductions for the *dnaJ* mutants (*P*<0.05) except for the DnaJ D248fs mutant (Fig. 3C, Table S4). Although the *dnaJ* deletion mutant had lower twitching motility this is likely to be due to slow growth as seen in the colony size and liquid culture in Fig. 2.

**Fig. 3.**
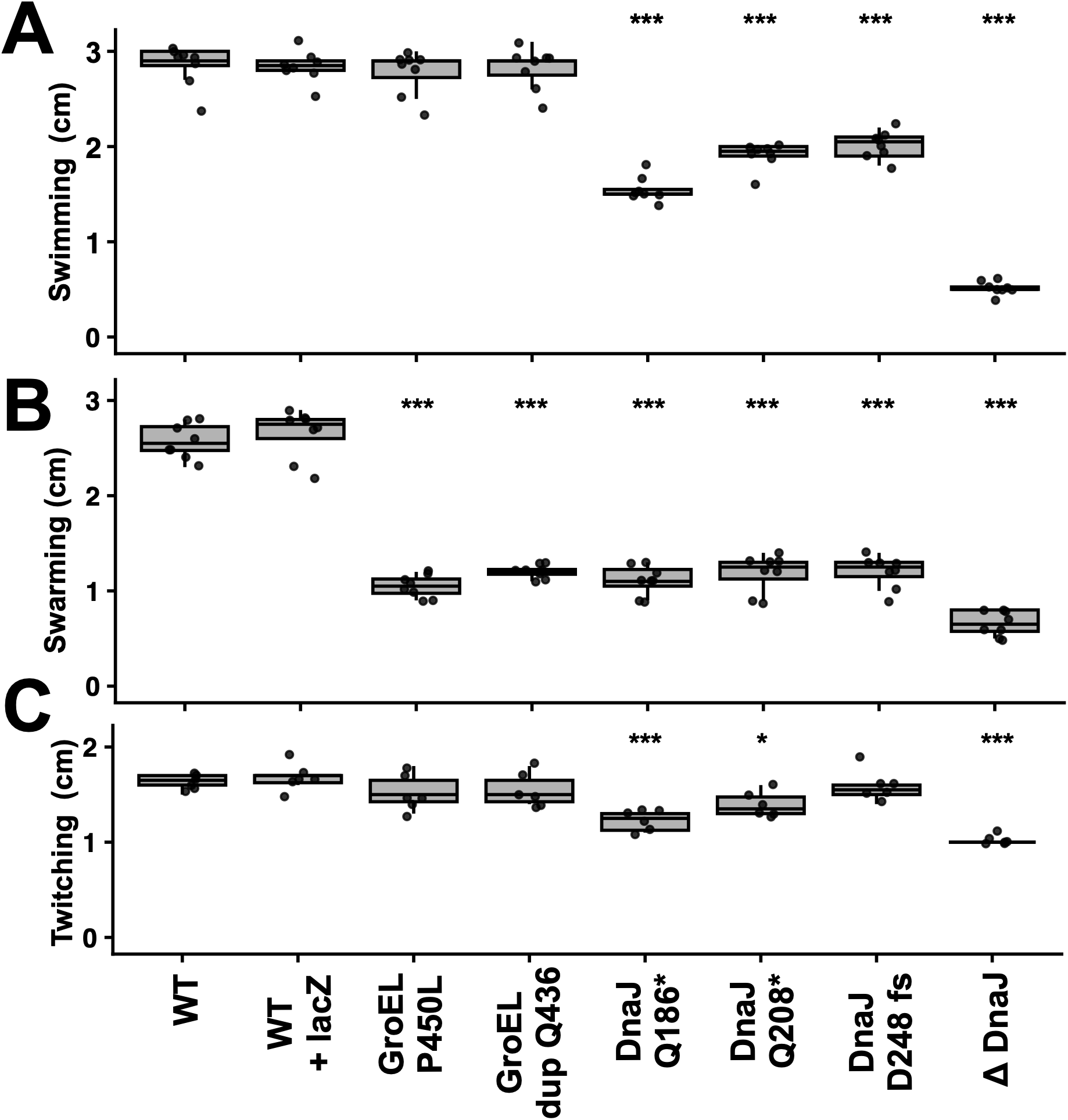
Motility of reconstructed DnaJ and GroEL mutants. **(A)** Swimming motility assay (0.3% agar, *n* = 8, Table S2), **(B)** Swarming motility assay (0.6% agar, *n* = 8, Table S3) **(C)** Twitching motility assay (1.0% agar, *n* = 6, Table S4). Error bars indicate the standard deviation of biological replicates. Statistical significance against the wild type was evaluated with Dunnett’s T3 test and shown as * *P* < 0.05, ** *P* < 0.01, *** *P* < 0.001.

### Mutations in *dnaJ* and *groEL* confer a fitness advantage under static conditions

We performed pairwise competition fitness assays between reconstructed mutants and the ancestral wild-type strain with *lacZ* under static culture conditions for 96 hours, to determine whether mutations in *dnaJ* and *groEL* provide a fitness benefit under conditions favouring biofilm growth. We initiated the competitions with mutants at a low starting frequency (∼1%) relative to the ancestral strain (∼99%), to assess the ability of each mutant to invade and increase in frequency within a predominantly wild-type population. We observed highly significant positive selection coefficients (Dunnett’s T3 test, *P* < 10^-4^) for all reconstructed mutants, except one, indicating a consistent fitness advantage over the ancestral strain (Fig. 4, Table S5). The exception was the DnaJ Q208* mutant that also had an increase in fitness on average (selection coefficient average = 0.26, median = 0.18, *P* = 0.10), but that appeared to have a bimodal distribution with some replicates close to wild type fitness and some similar to the other mutants causing a high standard deviation. This variation is likely to represent real biological variation, rather than technical issues such as low colony counts, but its source is not known and it could include stochastic events during biofilm initiation, secondary mutations, phenotypic bistability or high sensitivity to environmental conditions. While there was variation in the selection coefficients between the different mutants these are not necessarily biologically relevant and can be impacted by differences in the number of starting cells, differential cell-cell adhesion and sampling bias when small numbers of colonies are counted. These results indicate that the mutations in *dnaJ* and *groEL* confer a selective advantage in environments that favour biofilm formation, such as static incubation.

**Fig. 4.**
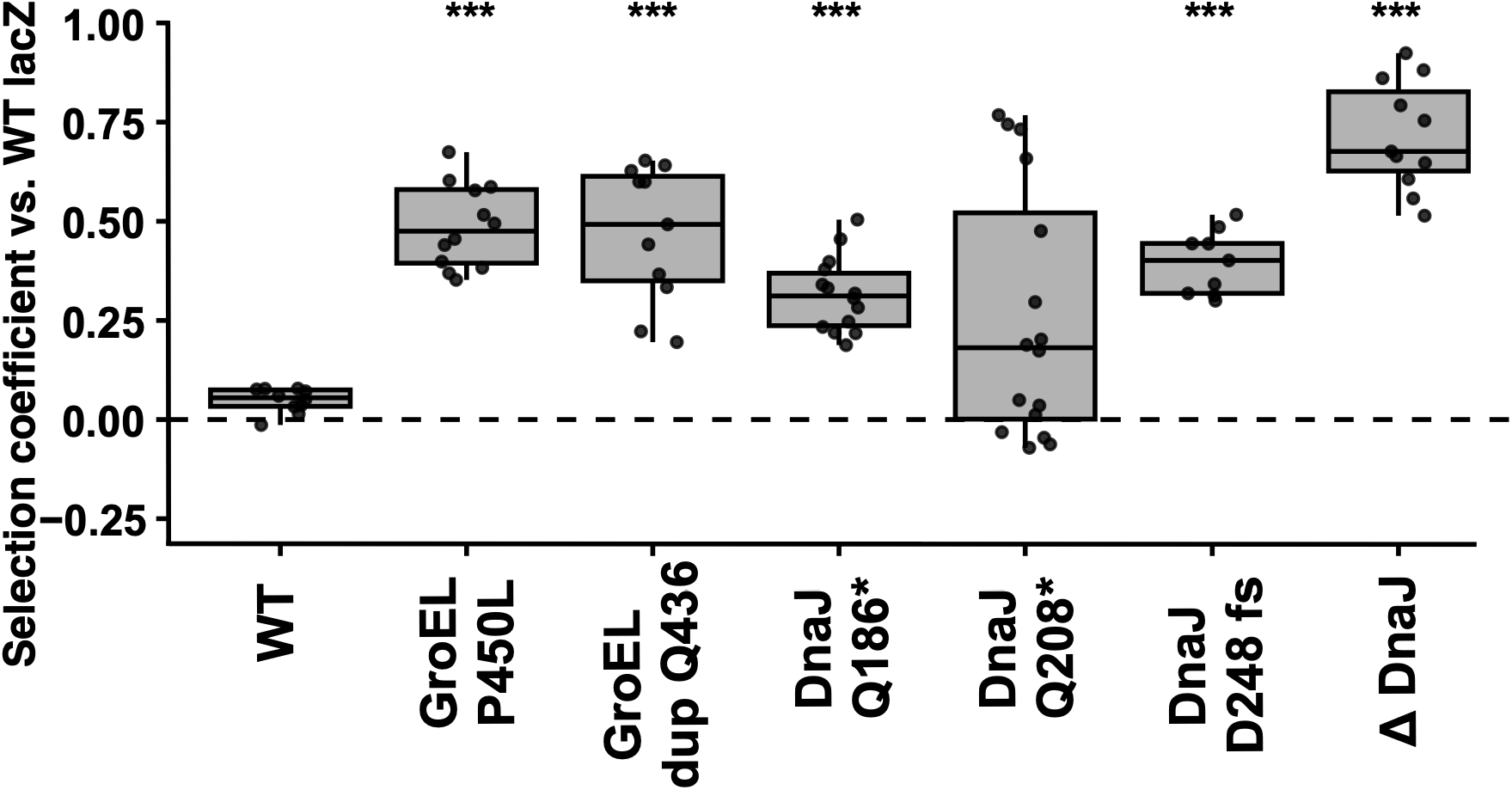
Selection coefficients of *dnaJ* and *groEL* mutant strains. Selection coefficients of *Pseudomonas aeruginosa* strains carrying mutations in the molecular chaperone genes *groEL* and *dnaJ* relative to a wild type strain with *lacZ*. Boxes represent the 1^st^ and 3^rd^ quartile with the line showing the median selection coefficient for each mutant strain Whiskers indicate the highest and lowest value. Each biological replicate is shown as a black dot. Statistical significance against the reference competition (WT vs. WT+ *lacZ*, see Materials and methods for details) was evaluated with Dunnett’s T3 test and shown as * *P* < 0.05, ** *P* < 0.01, *** *P* < 0.001. Source data is available in Table S5.

### Biofilm formation is not sensitive to enzymatic degradation of major matrix components

We grew static cultures of DnaJ Q186* and GroEL dup Q436 mutants with hydrolytic enzymes added targeting polysaccharides (cellulase), proteins (proteinase K), and extracellular DNA (DNase I) to investigate if any of them could disrupt biofilm development. None of the enzyme treatments resulted in an observable reduction in biofilm formation at the air-liquid interface compared with untreated controls suggesting no major effects by degradation of individual matrix components (Fig. 5A). This suggests that biofilm formation at the air-liquid interface in the *dnaJ* and *groEL* is not strongly dependent on a single matrix component targeted by these enzymes.

**Fig. 5.**
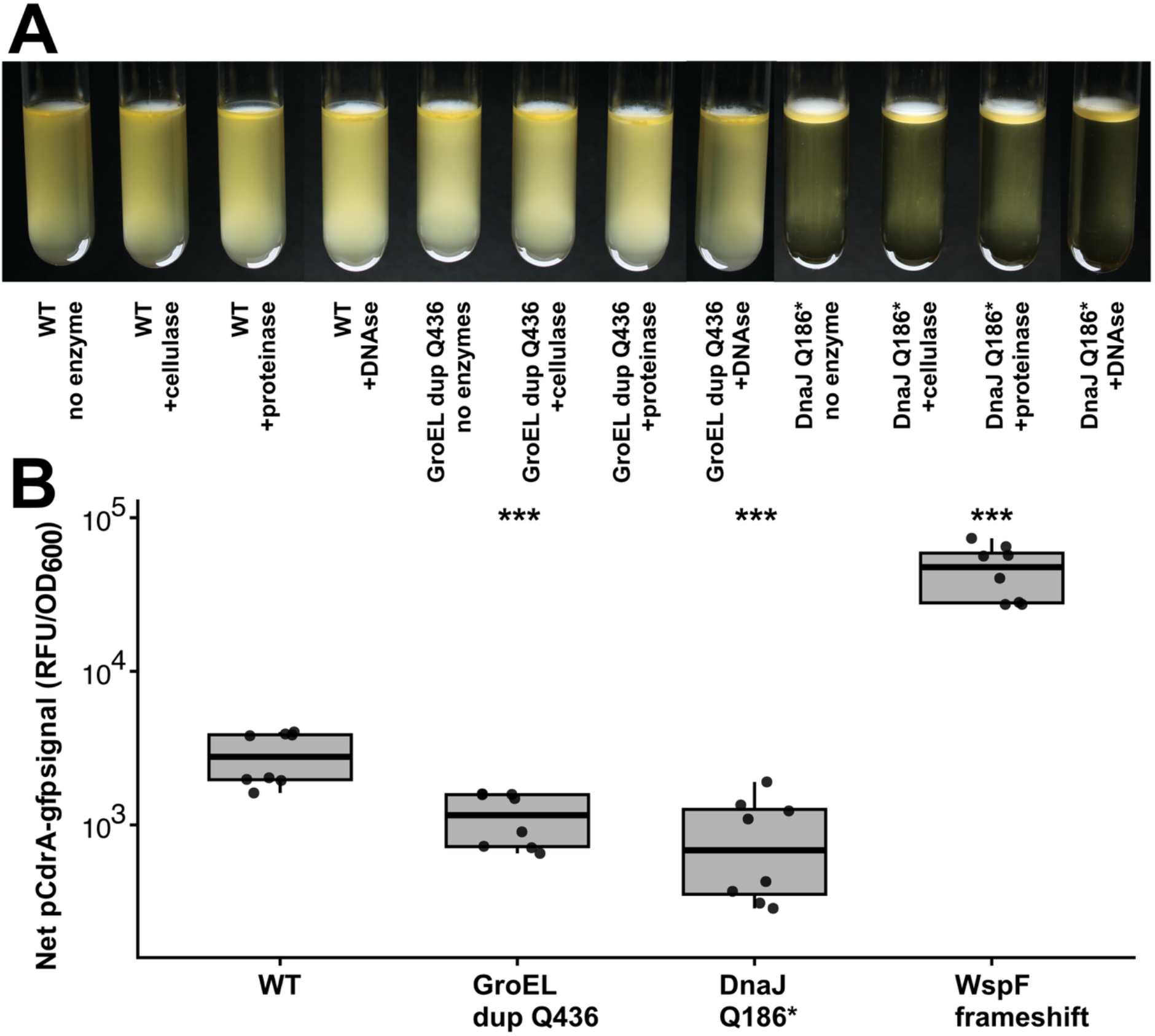
(A) Effects of enzymatic treatments on biofilm formation by wild-type and mutant *Pseudomonas aeruginosa* strains. Biofilms were grown in the absence of enzymes (control) or in the presence of cellulase, proteinase K or DNase I. Images were collected after 16 hours of incubation under identical growth conditions and are representative of independent biological replicates. (**B) Measurement of intracellular c-di-GMP levels using the pCdrA::gfpC reporter.** Net signal is the fluorescence per OD600 of each strain carrying pCdrA-gfpC minus that of the same strain without the plasmid. Points are individual wells and boxes show the median and interquartile range and error bars the mean ± 1 SD. Fold-changes relative to the wild type and Dunnett-adjusted *P* values are from a linear model of log2 net signal with strain and day as factors (*** *P* < 0.001). Source data is available in Table S6.

We also wanted to test if the DnaJ and GroEL mutants had increased c-diGMP, similarly to wrinkly spreader mutants, as improper folding of regulators of diguanylate cyclases could lead to their activation. The intracellular c-di-GMP reporter activity was quantified using the plasmid pCdrA::gfpC (20) where the c-di-GMP responsive *cdrA* promoter controls transcription of a green fluorescent protein gene. A spontaneous wrinkly spreader mutant (WspF frameshift after D254) was used as positive control and had 16-fold higher fluorescence than the wild type (Fig. 5B, Table S6). The DnaJ Q186* and GroEL dup Q436 mutants instead had lower fluorescence, 0.25× and 0.4× wildtype respectively, suggesting that they do not have increased c-di-GMP levels (Fig. 5B, Table S6).

## Discussion

Biofilm formation is a major adaptive strategy employed by *Pseudomonas aeruginosa* in a diversity of structured and nutrient-limited environments (1,4). Previous studies showed that experimental evolution allows the rapid emergence of different mutants with enhanced surface colonization and biofilm-forming capacity under static growth conditions due to selection for access to oxygen at the air-liquid interface (5,21). While the evolution of wrinkly spreader types is highly repeatable across different *Pseudomonas* species (6,8–11), there is a diversity of alternative genetic and phenotypic solutions to increase colonization of the air-liquid interface with each strain using its own unique solutions repeatedly, often influenced by local mutational hot spots (7,8,11,15–17,22). Here we identify mutations in chaperone genes as a new type of adaptive mutants with increased biofilm formation at the air-liquid interface.

Competition assays showed that all except one of the reconstructed mutants exhibited positive selection coefficients and successfully invaded largely wild-type populations under static conditions, confirming that most of the *dnaJ* and *groEL* mutants are expected to rapidly outcompete the wild type under static experimental evolution. The exception here is the DnaJ Q208* mutant that had very large variation in selection coefficients between biological replicates for unknown reasons. The observed altered colony morphologies of the *groEL* and *dnaJ* mutants differed from the typical rugose small colony variant (wrinkly spreader) morphotypes, indicating a distinct mechanism of biofilm adaptation rather than activation of c-di-GMP signalling. We also found an association between biofilm-adapted mutants and reduced motility, which has been predicted to be a key contributor to increased ability to colonize the air-liquid interface (8). Reduced motility may result from a reallocation of cellular resources toward matrix production and surface attachment, which could provide a selective advantage (23). Another possibility is that loss of motility is not adaptive per se but rather a side effect of disrupted flagellar function as DnaJ is required for flagellum synthesis in *E. coli* (24). The observation that the *groEL* mutants have similar swimming motility as the ancestor, indicating normal flagellar function, suggests that their reduced swarming motility is instead due to disruption of other parts in the large network involved in swarming motility (25).

An important observation is that most *dnaJ* mutations were loss-of-function mutations, including frameshifts and premature stop codons, but none occurred within the highly conserved N-terminal J-domain. This domain is responsible for interaction with DnaK and stimulation of DnaK ATPase activity, functions that are essential for the DnaJ-DnaK chaperone cycle (18,19). The absence of mutations in the J-domain suggests that preservation of this region is important. Given that the slow growing *dnaJ* deletion mutant can also outcompete the ancestor this appears to be a fitness barrier rather than an absolute requirement. Many of the *dnaJ* mutants lost the entire substrate handling part of the protein and four mutations hit zinc centre II (C169del, C188F, C191S, C191Y) that is essential for the *in vivo* and *in vitro* function of DnaJ (26), while none hit zinc centre I. DnaJ deletion mutants have previously been found to have reduced biofilm formation, phenazine production and eDNA release in *P. aeruginosa* and *Pseudomonas cichorii* JBC1 (27,28). This difference can be explained by dissimilar biofilm assays, where we focus on adaptive biofilm formation at the air-liquid interface rather than adherence, and that the mutations found in our experimental evolution study were not complete loss-of-function variants.

Mutations in a second chaperone gene, *groEL,* provide further support for a role of protein-folding pathways in biofilm adaptation. GroEL functions together with GroES to facilitate the folding of numerous cellular proteins, including regulatory proteins involved in stress responses and cellular physiology (29). Interestingly, the mutations identified in this study were not located within the canonical GroEL-GroES-binding region or close to a catalytic residue but rather in the intermediate and equatorial domains of GroEL meaning that there is likely no direct disruption of GroEL-GroES interaction. Instead, these mutations may alter conformational dynamics or folding efficiency of subsets of client proteins. The non-conservative nature of the amino acid substitutions, being changes between proline and leucine, suggest major structural effects for the buried P450L mutant and the L187P mutant is close to the G192 residue that plays a key role in the movement of the apical domain that leads to GroES binding and encapsulation of substrates (30).

The higher frequency of mutation in *dnaJ* compared to *groEL* can be explained largely by a difference in mutational target size where many different partial loss-of-function mutations in *dnaJ* are possible while more specific mutations are required in *groEL* as it is an essential gene. More unexpected are the many cases of repeated Q-to-stop mutations in *dnaJ*. These could potentially be explained by an increased mutation rate at certain CAG codons as found for *nlpD* mutants in *Pseudomonas fluorescens* where one hotspot with ∼5000-fold increase in mutation rate result in deterministic appearance of an adaptive cell-chaining mutant under static incubation (16).

There are numerous possible mechanisms connecting protein misfolding to increased biofilm formation. In the simplest scenario, failure of a single phosphodiesterase or regulatory protein to fold properly could lead to activation of c-di-GMP production similarly to how loss-of-function mutations in *wspF,* encoding a negative regulator of the diguanylate cyclase WspR, is the main mutational route to the wrinkly spreader phenotype (6,8). The relatively high motility, lack of wrinkled colony morphology and low signal for the c-di-GMP reporter for the *dnaJ* and *groEL* mutants do not support this mechanism. Another possibility is that exopolysaccharide production is increased when flagellar function is indirectly disrupted as flagellar mutants overexpress Pel and Psl and are selected at high frequency in biofilms (31). Increased protein misfolding can also activate multiple cellular stress responses, including the σ^32^ heat shock sigma factor that is regulated post-translationally by DnaK-DnaJ-GrpE and where C-terminal *dnaJ* mutations are expected to result in constitutive heat-shock-regulon induction (32).

How the mat is physically held together at the air-liquid interface and what its matrix is composed of remains unresolved, and there are many possibilities. *P. fluorescens* mutants evolved under similar conditions have been found to be able to use at least three different exopolysaccharides (7,33,34), changed surface properties through lipopolysaccharide O-antigen modification (15) and cell-chaining (16), while adhesins (35) and extracellular DNA (36) are major contributors to biofilm formation in different *Pseudomonas*. Although insights into biofilm matrix composition can be gained by enzymatic degradation assays targeting polysaccharides, proteins, and extracellular DNA (3,4) there was no obvious reduction in biofilm formation following treatment with cellulase, proteinase K, and DNase I here. This could be either because the matrix may be composed of a robust and possibly redundant network of multiple interacting extracellular constituents or that the molecular component is not sensitive to these enzymes, such as an amyloid protein or a cellulase-resistant exopolysaccharide. Each of these possibilities would call for a different experimental approach, and the mechanisms through which *dnaJ* and *groEL* mutations enhance biofilm formation may in any case involve broader physiological or regulatory changes rather than alteration of a single matrix component.

Given the central cellular functions of DnaJ and GroEL as key parts of chaperones, disruption of their functions is likely to have major deleterious effects that could limit the role of these mutants during infections. Because there are also many possible mutations in these genes with similar effects it is unlikely to find identical mutations repeatedly in clinical isolates. We did find one single example where the mutation GroEL L187P was found both here and in the strain *Pseudomonas aeruginosa* PA-VAP-2 that was isolated from a patient with ventilator associated pneumonia, suggesting that these mutations are rarely present also in natural populations. While *dnaJ* and *groEL* may not be major pathoadaptive genes (14), our findings point to a role for chaperones and protein misfolding in the regulatory networks underlying biofilm formation and identify yet another type of mutants with increased ability to colonize the air-liquid interface.

## Materials and methods

### Strains and media

*Pseudomonas aeruginosa* PAO1 (GenBank: genome AE004091 (37)) strain and its derivatives were used for all experimental evolution and phenotypic characterization. *E. coli* DH5α λpir and pEX18Gm (Genbank: AF047518.1 (38)) were used for cloning of PCR products. Tryptic soy broth (17 g tryptone, 3 g soytone, 2.5 g glucose, 5 g NaCl and 2.5 g K_2_HPO_4_ per litre) supplemented with 10 mM MgSO_4_ and 0.2% glycerol (here after referred to as TSBGM) was used to culture PAO1 for experimental evolution and fitness assays. Lysogeny broth (LB) (10 g tryptone, 5 g yeast extract, 5 g NaCl per litre) was used for genetic engineering and LB without NaCl supplemented with 8% sucrose was used for counter-selection of the *sacB* marker. Solid media were composed of TSB-GM or LB with 1.5% agar. All strains were grown at 37°C. Gentamicin (10 mg l^−1^) was used for *E. coli*, gentamicin (60 mg l^−1^) for *P. aeruginosa*, and nitrofurantoin (50 mg l^−1^) was used to inhibit growth of *E. coli* donor and helper cells after conjugation. All strains were stored at −80°C in LB with 10% DMSO (dimethyl sulfoxide).

### Experimental evolution

To initiate experimental evolution, 1 mL of TSBGM medium was inoculated with approximately 10³ cells derived from independent overnight cultures. These cultures were started from different single colonies displaying a smooth wild-type phenotype, ensuring that any observed new adaptive mutants arose independently and were not due to pre-existing genetic variation in the freezer stocks. Cultures were grown in 96 deep-well plates (1.1 mL capacity, round-walled polypropylene; Axygen Corning Life Sciences) at 37°C for five days without shaking. Wells along the plate’s perimeter were filled with media only to minimize edge effects caused by evaporation and used as contamination controls. Cell sampling was performed using a 1µL plastic loop, collecting material from the bottom, edges, and surface of the air-liquid interface. Samples were transferred to 2.0 ml tubes containing TSBGM medium and vortexed thoroughly. Appropriate dilutions were plated on TSBGM agar and incubated for 24 hours at 37°C. Plates were screened for colonies with new divergent morphology different from the well-known WS and *lasR*^-^ morphotypes, and one colony per well was randomly selected based on its location on the agar surface. It is important to note that this sampling method does not accurately represent the overall mutant frequency in the population; the absence of WS, DnaJ or GroEL mutants on plates does not confirm their absence in the culture, as they may exist at frequencies below ∼1%. All mutants were streaked twice for isolation before overnight growth in LB and subsequent freezing.

### Genome sequencing to find the mutations

We isolated genomic DNA with Genomic DNA Purification Kit (Thermo Fisher) for genome sequencing. DNA libraries for sequencing were prepared using the NEBNext Ultra II FS DNA Library Prep Kit for Illumina (New England BioLabs). The DNA libraries were quantified using a Qubit dsDNA HS kit and a Qubit 2.0 Fluorometer (Thermo Fisher). MiSeq (Illumina) was used to perform 250 bp paired end sequencing on the prepared libraries (Illumina MiSeq Kit V2 500 cycles). Sequencing data were analyzed using Geneious Prime software for Mac (v2022.0.2) with reads assembled against the *Pseudomonas aeruginosa* PAO1 (GenBank: genome AE004091 (37)). We then used Sanger sequencing (Eurofins Genomics) of these candidate genes to find the mutations in mutants with similar colony morphologies.

### Genetic engineering

We reconstructed three *dnaJ* mutations, and two *groEL* mutations in the PAO1 ancestor using a two-step allelic replacement protocol with the mobilizable pEX18Gm suicide plasmid (GenBank AF047518.1) (39) to confirm the role of the mutations in causing the adaptive phenotype. Deletion of the *dnaJ* gene in PAO1 was also performed using the same method using SOE-PCR to generate fragments surrounding the operons as previously described (7,8). We also constructed a wild type PAO1 strain expressing *lacZ* using a mini-Tn7 transposon that allows site-specific integration downstream of the *glmS* gene to allow for blue-white screening in competition experiments. We inserted pUC18R6K-mini-Tn7T-Gm::lacZ, with *lacZ* (DQ296495) from pUIC3 with a J23105 promoter (https://parts.igem.org/Part:BBa_J23105) and a BBa_B0034 ribosomal binding site (https://parts.igem.org/Part:BBa_B0034) between ApaI and PstI sites. The pUC18R6K-mini-Tn7T-Gm plasmid (40) was a gift from Herbert Schweizer (Addgene plasmid # 65022; https://www.addgene.org/65022/; RRID:Addgene_65022) Then we introduced pFLP3 plasmid (Addgene #64946, (41)) by conjugation and removed the FRT-flanked gentamicin resistance marker through FLP recombination. We confirmed all strain constructions with PCR followed by Sanger sequencing of the genomic region modified. All oligonucleotide primers are available in Table S7.

### Biofilm assay

The ability of *dnaJ* and *groEL* mutants to establish and maintain biofilms at the air-liquid interface was investigated under static growth conditions. Individual clones were recovered from −80°C DMSO stocks by streaking onto LB agar plates. A single isolated colony was used to inoculate 2 mL TSBGM and cultured overnight at 37°C shaking. The resulting cultures were diluted 1:1000 into 5 mL fresh TSBGM and incubated statically at 37°C. Biofilm formation was monitored over time, and pellicle development at the air-liquid interface was visually assessed and recorded by photography.

### Motility assays

We conducted three types of motility assays to measure the swimming, swarming and twitching ability of the mutants compared to the wild type. We performed swimming motility assay in TSBGM plates containing 0.3% agar (BD), swarming motility assay on TSBGM plates containing 0.6% agar (BD) and twitching motility assay in TSBGM plates containing 1% agar (BD). We measured the diameter of the strains after 24 h of growth at 37°C. Statistical analyses were performed in R 4.5.3 with mutants compared to the wild type with Dunnett’s T3 test (multcomp 1.4.32).

### Fitness assays

We performed invasion competition fitness assay following previously established protocols (7–9). The experimental conditions were chosen to mimic the early colonization dynamics at the AL interface, in which a rare biofilm mutant colonizes the surface and begins to expand in the relative absence of competing mutant genotypes. We conducted this invasion fitness assay by mixing the WS mutant with the wild type at an approximately 1:99 starting ratio using a 1000-fold dilution of the wild type from an overnight culture. We conducted the assay under the same conditions as for the experimental evolution for 96 h. The cultures were vortexed and suitable dilution plated on LA plates with 50 mg/L X-gal (5-bromo-4-chloro-3-indolyl-β-D-galactopyranoside). The number of colonies with the expected colony morphology and colour were counted after 24 h. Plates with too many colonies that could not be distinguished or too few colonies, resulting in one of the competitors having zero colonies, were excluded. We calculated selection coefficients (s) as previously described (42): s = [ln(R(t)/R(0))]/[t] where R is the ratio of the mutant to the wild type + *lacZ* and t is the number of generations of the entire population during the experiment determined by viable counts at the start and end of the experiment. A 50:50 competition between the wild type and wild type with a *lacZ* marker was used to measure the cost of the marker (s = 0.048, (95% CI 0.026–0.070, *P* = 8 × 10⁻⁴). Statistical analyses were performed in R 4.5.3 with mutants compared to the wild type vs. wild type + *lacZ* selection coefficients by Dunnett’s T3 test.

### Enzymatic disruption of biofilm matrix components

Previous studies showed that this methodology enabled the assessment of the relative importance of polysaccharides, proteins, and eDNA in supporting the structural architecture of biofilms formed by evolved *P. aeruginosa* clones (43–45). We added three hydrolytic enzymes, cellulase (Tokyo Chemical Industries Co), proteinase K (Thermo Scientific) and DNase I (Thermo Scientific) at the time of inoculation to probe the structural basis of biofilm formation at the air-liquid interface. We inoculated a single colony from the plate into 2 ml TSBGM and incubated at 37°C shaking overnight. We diluted the overnight cultures 1:1000 into fresh 5 ml TSBGM adding one of the following enzymes: 425 U cellulase, 12 U proteinase K, 10 U DNase I or no hydrolytic enzyme (control). We incubated cultures statically at 37°C to promote biofilm formation at the air-liquid interface. We observed biofilm development visually and documented by photography.

### Construction of c-di-GMP Reporter Strains

Plasmid DNA containing the c-di-GMP-responsive reporter construct pCdrA::gfpC was isolated cfrom *E.coli* using the QIAprep Spin Miniprep Kit (Qiagen, Germany). The pCdrA-gfpC plasmid was a gift from Tim Tolker-Nielsen (Addgene plasmid # 111614; http://n2t.net/addgene:111614; RRID:Addgene_111614) (20) The pCdrA::gfpC plasmid was introduced into *Pseudomonas aeruginosa* wild type, WspF D254 frameshift (positive control), GroEL dup Q436, and DnaJ Q186* strains by electroporation. Briefly, electrocompetent cells of each recipient strain were prepared by centrifugation and washing with 300 mM sucrose and mixed with purified plasmid DNA in electroporation cuvettes. Immediately after pulsing, cells were recovered with 1 mL of LB and incubated with shaking for 2 h at 37°C. The cultures were then plated on selective LB agar supplemented with 50 μg/mL gentamicin and incubated overnight at 37°C.

### Microtiter plate-based c-di-GMP reporter assay

The intracellular c-di-GMP levels of the *Pseudomonas aeruginosa* PAO1 wild type, WspF D254 frameshift, GroEL dup Q436, and DnaJ Q186* strains were assessed using the plasmid-based c-di-GMP reporter pCdrA::gfpC. Individual clones were recovered from −80°C DMSO stocks by streaking onto LB agar plates. A single isolated colony was used to inoculate 2 mL TSBGM and cultured overnight at 37°C shaking. The resulting cultures were diluted 1:1000 into 1 mL fresh TSBGM and incubated statically at 37°C for 16 h. The entire culture was then transferred to sterile microcentrifuge tubes and homogenized by vortexing. The culture was resuspended in 1mL phosphate-buffered saline (PBS) and 200 μL was transferred to a 96-well flat-bottom microplate. Fluorescence (excitation 485/20, emission 535/25) and optical density (OD600) were measured using a microplate reader (Spark Cyto, Tecan). Reporter output was expressed as relative fluorescence units per OD600 (RFU/OD600). For each strain the background-corrected net signal was obtained by subtracting the blank-corrected RFU/OD600 of the plasmid-free strain from that of the same strain carrying pCdrA-gfp(C). The assay was carried out on two separate days, with four wells per strain per day (n = 8 per strain). Net signals were log2-transformed before statistical analysis and strain differences were assessed with a linear model containing strain and day as fixed factors. Each mutant was compared with the wild type using Dunnett’s many-to-one procedure implemented in multcomp::glht. Analyses and visualization were done in R 4.5.3 using dplyr 1.2.1, tidyr 1.3.2, stringr 1.6.0, multcomp 1.4.32 and ggplot2 4.0.3.

## Acknowledgements

This work was supported by the Kempe foundations (SMK-1858.1), Carl Trygger’s Foundation for Scientific Research (CTS 19:204), O. E. och Edla Johanssons vetenskapliga stiftelse, Åke Wiberg’s foundation (M18-0142), Swedish research council (2019-04859) and Magnus Bergvall’s Foundation [P.A.L]. The funders had no role in study design, data collection and analysis, decision to publish or preparation of the manuscript. This work has been cleared for public release by Los Alamos National Laboratory (LA-UR-26-30681).

## Author contributions

A.B.: conceptualization, investigation, methodology, resources, visualization, writing— original draft, writing—review and editing; J.T.P.: conceptualization, investigation, investigation, writing—review and editing; D.S..: investigation; P.A.L.: conceptualization, formal analysis, funding acquisition, investigation, methodology, funding acquisition, project administration, supervision, writing—review and editing.

